# Airway neuroendocrine cells sense changes in their ionic environment to trigger protective reflexes

**DOI:** 10.64898/2026.12.10.772779

**Authors:** Ellie Hilgert, Summer Shijia Li, Peter Clandinin, Kevin Cordero, Samira Nazertehrani, Laura F. Seeholzer

## Abstract

Water aspirated into the airway evokes a strong reflexive response across mammalian species, which includes protective swallows, apneas and coughs. However, which property of aspirated water triggers these reflexes, and which cells detect it, has been debated for decades. Here, we show that depletion of extracellular chloride is sufficient to evoke protective swallowing independently of hypo-osmolarity or acidification, with stepwise reductions of luminal chloride producing a graded behavioral response. Moreover, chloride depletion did not activate the airway epithelium broadly, but was instead detected by two specialized populations marked by *Ascl1^CreERT2^*: solitary neuroendocrine (NE) cells and Pkd2l1^+^ type III taste cells. Ablating Pkd2l1^+^ cells reduced swallowing evoked by weak acids but left responses to chloride depletion intact. In contrast, ablating the broader Ascl1^+^ population nearly abolished chloride-depletion-evoked responses. Our work reveals a fall in luminal chloride as a sensory cue for the aspiration of water, and identifies NE cells as sentinels that monitor the ionic composition of the fluid lining the airway.

**One-Sentence Summary:** Airway neuroendocrine cells detect aspirated water by sensing a fall in extracellular chloride.

---

With every swallow, the entrance to the respiratory tract closes as material is moved over the larynx and into the esophagus^1^. When closure is mistimed or incomplete, food or liquid can be aspirated into the airway where it can obstruct airflow, damage the lung or lead to aspiration pneumonia^2,3^. Impaired swallowing, or dysphagia, is common in older adults and patients with neurological disorders, including stroke, Parkinson’s disease and dementia^3–5^. Aspiration and its complications are major causes of morbidity and mortality in these populations^3–5^. Aspirated material must therefore be detected and expelled rapidly. The first tissue aspirated material contacts is the larynx, an ultrasensitive structure tuned to detect both mechanical forces and a broad range of chemical stimuli^6^. Indeed, airway protection is the oldest function of the larynx, predating its roles in regulating airflow and in phonation^7,8^.

Sensory afferents of the superior and recurrent laryngeal nerves densely innervate the larynx and are necessary for conveying signals to brainstem centers that evoke airway protective reflexes^9,10^. These sensory neurons, together with a ring of taste buds at the top of the larynx, were long assumed to be the primary detectors of all airway stimuli^9–11^. However, recent work has identified a diffuse network of solitary epithelial cells that sense harmful substances and trigger protective reflexes^12–15^. This network includes tuft cells, which detect bitter compounds and bacterial by-products, and neuroendocrine (NE) cells, which respond to water and acid^12–15^. The mechanism underlying bitter-evoked reflexes is relatively well characterized. A subset of laryngeal tuft cells detects bitter compounds through type 2 taste receptors and releases ATP through CALHM1/3 channel synapses^13^. In NE cells, water raises intracellular calcium and drives vesicular ATP release, but how water activates these cells remains unknown^12^.

Few tissues contact solute-free water, but in those that do, water detection is well understood. When the epidermal barrier is breached, water excites cutaneous nociceptors through the osmotically activated cation channel TRPV4^16^. Water is also sensed as hypotonicity in insects, but through the degenerin/epithelial sodium channel Ppk28^17^. In contrast, water is sensed on intact skin by its mechanical and thermal consequences, with PIEZO2-dependent mechanoreceptors sensing droplets and the cold receptor TRPM8 reporting evaporative cooling^18,19^. Likewise, nematodes construct a sense of moisture from cold and tactile input^20^. Finally, on the mammalian tongue, water washes bicarbonate from the saliva, and the resulting transient acidification is detected by acid-sensing taste receptor cells^21^. In these examples, water is sensed through the consequences of diluting extracellular ions: hypo-osmotic swelling, acidification, evaporative cooling and mechanical deformation.

Which of these consequences is detected in the airway has been debated for decades, with water’s potency variously attributed to low osmolarity^22^, mechanical stimulation^23^, depletion of sodium^24^, depletion of chloride or permeant anions more generally^25,26^, depletion of all ions^27,28^, or a combination of osmotic and ionic effects^29–31^. However, the airway surface liquid is bicarbonate-rich^32^, and responses to water have not, to our knowledge, been measured with luminal pH held constant. Therefore, whether aspirated water is sensed as acidification, as it is on the tongue^21^, remains unresolved. Here, we sought to identify the physicochemical properties of water that initiate protective swallowing and determine the cellular mechanism of detection.

## RESULTS

### Depletion of extracellular chloride initiates airway protective reflexes

When foreign substances such as water are aspirated, coughing moves them out of the airway and swallowing directs the displaced material into the esophagus. To model this in mice, we slowly perfused liquids across the larynx and trachea while recording breathing and electromyographic (EMG) activity in the suprahyoid muscles^10,12^. We defined a swallow as an apnea that coincided with an EMG burst (Fig. 1A). Stimuli were perfused in a defined order and separated by external saline washes (140 mM NaCl, 5 mM KCl, 1.8 mM CaCl₂, 1 mM MgCl₂, 5 mM glucose, 10 mM HEPES). All experimental solutions are alterations of external saline and each experiment ended with a hyperosmotic NaCl challenge to confirm that the preparation remained responsive^10,12^ (Fig. 1B). To assess the reproducibility of these responses, two independent experimenters performed the complete experimental series at two institutions (Fig. 1C, D).

**Figure 1.**
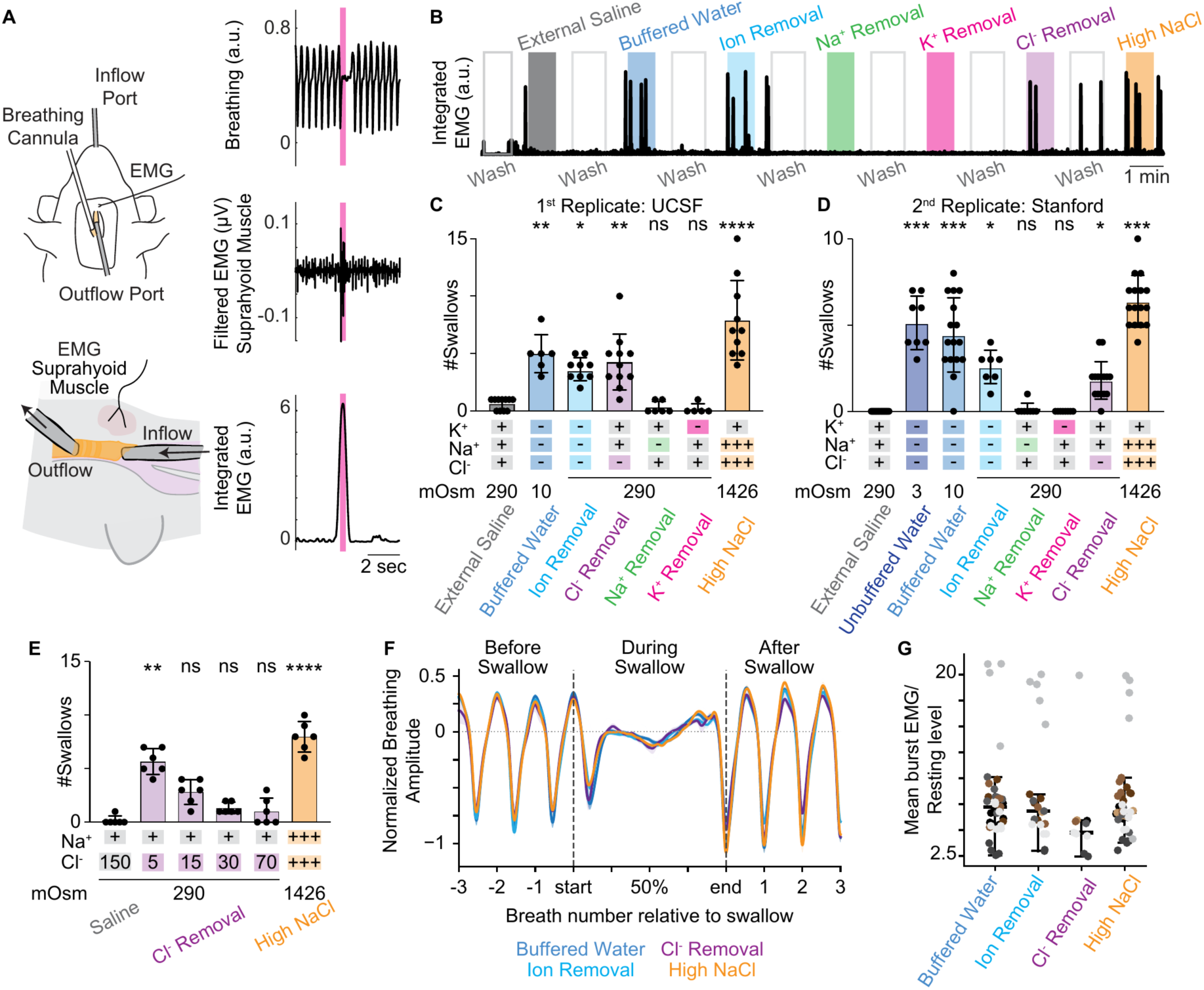
Depletion of chloride evokes swallowing. (A) Schematic of the laryngeal perfusion preparation (left) and representative trace (right) of breathing (top), filtered EMG (middle) and integrated EMG (bottom) during a laryngeal swallow. (B) Representative integrated EMG trace during sequential perfusion of external saline and experimental solutions. (C, D) Number of swallows evoked by each solution in two independent replicates (C: n = 6-11 mice, D: n = 7-15 mice). Ionic composition and osmolarity of each solution are indicated below. A gray [+] denotes the same ion concentration as external saline: 5 mM K^+^, 140 mM Na^+^ and 150 mM Cl^-^. All solutions were supplemented with 1.8 mM Ca^2+^ and 1 mM Mg^2+^. Kruskal-Wallis test with Dunn’s multiple comparisons test was performed comparing each solution to external saline (P < 0.001 for C, D). (E) Number of swallows evoked by solutions in which gluconate^-^ was progressively replaced with Cl^-^ at constant osmolarity, n = 6 mice. Friedman test with Dunn’s multiple comparisons test was performed (P < 0.0001). (F) Mean ± SEM (shading) of time-normalized respiratory traces around swallows evoked by each solution (n = 39, 21, 11 and 47 swallows for buffered water, ion removal, Cl^-^ removal and high NaCl, respectively; 8 mice). Traces show the three breaths preceding the swallow, the swallow itself stretched uniformly from onset to offset, and the three breaths following it. (G) Mean integrated EMG during the swallow burst, expressed as a ratio of each mouse’s resting integrated EMG. Each point is one swallow, colored by mouse (8 mice). Lines indicate the median and interquartile range. (A-F) Color indicates solution identity, as labeled in each panel. * P < 0.05, ** P < 0.01, *** P < 0.001 and **** P < 0.0001.

Consistent with previous reports^10,12^, perfusion of water evoked robust swallowing in both cohorts (Fig. 1C, D). Since acidification and hypo-osmolarity are two established mechanisms of water detection^16,21^, we asked whether either was required. Water buffered to a neutral pH (“Buffered Water”), and a solution in which all major ions were replaced with sorbitol to match the osmolarity of saline (“Ion Removal”), each still evoked swallowing (Fig. 1C, D). Therefore, neither hypo-osmolarity nor pH instability is necessary for aspiration-related reflexes (Fig. 1C, D). The persistence of swallowing in response to ion removal instead suggested that depletion of extracellular ions is sufficient to evoke a reflexive response.

Our ion-removal solution simultaneously depletes sodium, potassium and chloride. To determine whether the loss of a specific ion was sufficient for a reflexive response, we replaced each major ion with an impermeant substitute (NMDG^+^ and gluconate^-^ for Na^+^ and Cl^-^, respectively) or removed K^+^ from the solution. Ca²⁺ and Mg²⁺ were retained as chloride salts, leaving 5 mM residual chloride. Of these three manipulations, only chloride removal evoked swallowing; solutions lacking sodium or potassium did not differ from external saline (Fig. 1C, D). Notably, chloride removal evoked swallows regardless of the perfusion order of ionic solutions. Stepwise reduction in extracellular chloride concentrations, while controlling for osmolarity, produced a graded response (Fig. 1E), suggesting that sensory pathways within the larynx detect chloride concentration rather than its presence or absence. Importantly, swallows evoked by each stimulus were indistinguishable in respiratory pattern and EMG burst amplitude (Fig. 1F, G), indicating that stimulus identity sets how many swallows occur rather than their form. Overall, these experiments establish chloride depletion as a sufficient stimulus for airway protective reflexes.

### Acid-sensitive cells respond to chloride depletion but are not necessary for chloride-evoked swallowing

On the tongue, acid-sensing type III taste cells are necessary for both water-evoked responses in taste nerves and for normal behavioral discrimination of water^21^. Since laryngeal taste buds have been proposed to detect aspirated material^10,11,33^, we therefore reasoned that type III taste cells within these structures might contribute to water detection in the airway. In both the tongue and the larynx, type III taste cells are labeled by *Ascl1^CreERT2^* and *Tg(Pkd2l1-Cre)*^12,34^, henceforth referred to as *Pkd2l1-Cre*. However, because *Ascl1^CreERT2^* also labels all solitary NE cells in the larynx, we first examined the more restricted population of laryngeal cells labeled by *Pkd2l1-Cre* (Fig 2A).

**Figure 2.**
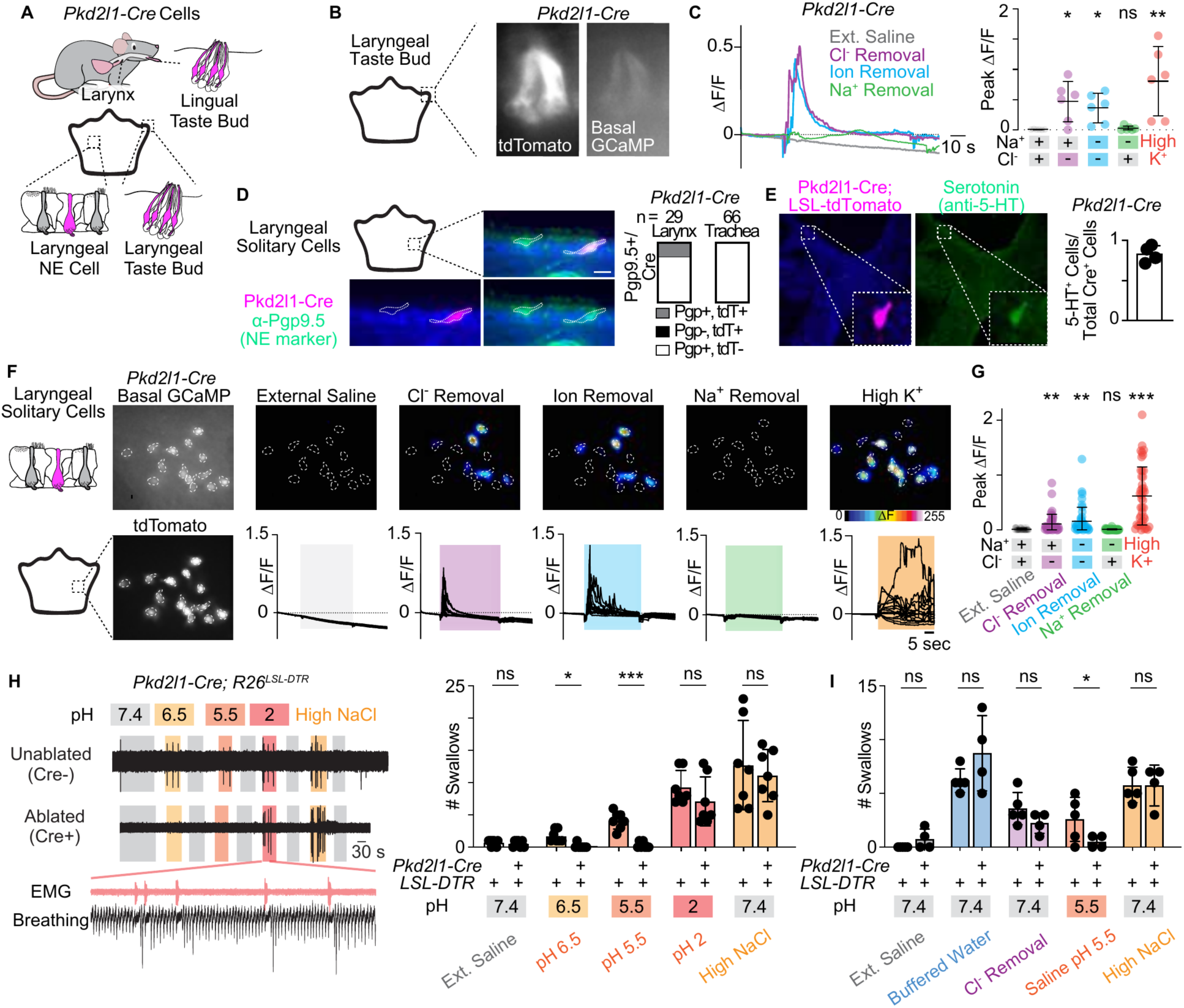
Laryngeal Pkd2l1^+^ cells respond to chloride depletion but are dispensable for chloride-evoked swallowing. (A) Schematic of the populations labeled by *Pkd2l1-Cre* (magenta). (B) tdTomato and basal GCaMP fluorescence in a laryngeal taste bud of a *Pkd2l1-Cre; R26 ^LSL-tdTomato-GCaMP6f^* mouse. (C) Representative ΔF/F traces (left) and peak ΔF/F (right) of laryngeal taste bud cells during perfusion of external saline (gray), Cl^-^ removal (purple), ion removal (blue), Na^+^ removal (green) and high K^+^ (orange). Ionic composition of each solution is indicated below; a gray [+] denotes the same concentration as external saline. n = 6 clusters from 4 mice; only one cluster was imaged per explant with occasionally two explants per mouse. Friedman test with Dunn’s multiple comparison test was performed comparing each solution to external saline (P < 0.01). (D) Solitary *Pkd2l1-Cre; R26^LSL-tdTomato^* cells (magenta) co-stained for the NE cell marker Pgp9.5 (green) and DAPI (blue); dotted lines outline labeled cells. Quantification (right) of overlap between Pgp9.5 and Cre labeling in larynx (n = 29 cells) and trachea (n = 66 cells) from 3-4 mice. Bars show the fraction of cells in each category: Pgp9.5^+^/tdTomato^+^ (gray), Pgp9.5^-^/tdTomato^+^ (black) and Pgp9.5^+^/tdTomato^-^ (white). In larynx, no tdTomato^+^ cell lacked Pgp9.5 immunoreactivity, but most Pgp9.5^+^ cells were unlabeled by Pkd2l1-Cre. In trachea, there were no tdTomato^+^ epithelial cells. (E) Solitary *Pkd2l1-Cre; R26^LSL-tdTomato^* cells (magenta) and serotonin immunoreactivity (anti-5-HT, green), with insets showing a single cell. Fraction of Cre-labeled cells immunoreactive for 5-HT (right), n = 4 mice. (F, G) Calcium responses of solitary laryngeal Pkd2l1-labeled cells (*Pkd2l1-Cre; R26^LSL-tdTomato-GCaMP6f^*). Basal GCaMP and tdTomato fluorescence (F, left), pseudocolored ΔF images (F, top) and traces (F, bottom) during perfusion of each solution, and peak ΔF/F (G). Dotted lines outline imaged cells. n = 42 cells from 4 mice. Friedman test with Dunn’s multiple comparison test was performed comparing each solution to external saline (P < 0.0001). (H, I) Swallowing evoked by solutions of decreasing pH (H, n = 7 mice) and chloride removal (I, n = 4-5 mice) in mice with Pkd2l1^+^ cells ablated (*Pkd2l1-Cre; R26^LSL-DTR^*) and in littermate controls (*R26^LSL-DTR^*), all treated with diphtheria toxin. Representative integrated EMG traces (H, left) and number of swallows (H, right, I). (I) Solutions were external saline, buffered water, Cl^-^ removal, external saline at pH 5.5, and high NaCl. External saline at pH 5.5 was included as a positive control for ablation in this cohort. Mann-Whitney test comparing responses in ablated and control mice for a given solution. Image scale bars 10 µm. * P < 0.05, ** P < 0.01, *** P < 0.001 and **** P < 0.0001. Color indicates solution identity, as labeled in each panel.

To test whether these cells detect chloride or ion depletion, we performed calcium imaging on laryngeal explants from *Pkd2l1-Cre*; *Rosa26^LSL-tdTomato,GCaMP6f^* mice as we perfused solutions of different ionic composition (Fig. 2B). We found that removal of chloride robustly activated Pkd2l1^+^ cells within the laryngeal taste bud (Fig. 2C). Responses were comparable whether chloride alone or all ions were removed, whereas removal of sodium evoked no response, matching the selectivity of evoked swallowing (Fig. 2C). Importantly, the same cells responded to high potassium, confirming that they remained excitable throughout the recording (Fig. 2C). Together, these data show that laryngeal type III taste cells in explants are activated by a fall in luminal chloride.

The *Pkd2l1-Cre* line also labeled a rare population of solitary cells in the larynx concentrated at the base of the arytenoid folds. This population was morphologically similar to the laryngeal NE cells, which are defined as solitary Pgp9.5^+^ epithelial cells^12^. Indeed, this Pkd2l1^+^ population was uniformly immunoreactive for Pgp9.5, but the majority of Pgp9.5^+^ cells were not labeled by *Pkd2l1-Cre* (Fig. 2D). Therefore, the solitary Pkd2l1^+^ cells represent a subset of laryngeal NE cells, anatomically distinct from those within taste buds. However, like the taste bud population, the majority of solitary Pkd2l1^+^ cells were immunoreactive for serotonin (Fig. 2E).

To determine whether chloride sensitivity is shared by both Pkd2l1^+^ populations, we next imaged the solitary Pkd2l1^+^ NE cells. These cells did not respond to perfusion of saline or to removal of sodium, whereas approximately half responded to removal of chloride or of all ions (Fig. 2F, G). Importantly, almost all cells responded to high potassium (Fig. 2F, G). Together, these data suggest that Pkd2l1^+^ cells are broadly excitable but heterogeneous in their sensitivity to chloride depletion.

In addition to being water-sensitive, Pkd2l1^+^ taste cells on the tongue respond to acid with a threshold near pH 6 and are necessary for the behavioral response to sour tastants such as citric acid^34,35^. The larynx is exposed to a range of acidities, including gastric contents (pH 2) during emesis and weakly acidic reflux (pH 5-6)^36,37^. To ask whether laryngeal Pkd2l1^+^ cells are required for aspiration reflexes evoked by acids or water, we depleted the taste bud and solitary populations using Cre-dependent expression of the diphtheria toxin receptor (*Pkd2l1-Cre*; *Rosa26^LSL-DTR^*). Cre-negative littermates (*Rosa26^LSL-DTR^*) served as controls, and both groups were treated with diphtheria toxin in parallel. Ablation driven by this Cre line previously established the role of these cells in sour taste^34^ and water detection^21^. Of note, this line also labels sensory neurons innervating the larynx, likely reflecting Cre expression in cells that do not express endogenous Pkd2l1, as previously observed in the geniculate ganglion^21^. These neurons would also be depleted by diphtheria toxin treatment.

Depletion of Pkd2l1^+^ cells reduced the number of swallows evoked by weakly acidic solutions (pH 6.5 and pH 5.5) relative to littermate controls (Fig. 2H). In contrast, responses to strongly acidic solutions (pH 2) and to water were unaffected (Fig. 2H, I). We previously found that these two stimuli activate the majority of laryngeal and tracheal NE cells, and that ablating the broader NE cell population attenuates the reflexes they evoke^12^. Given that Pkd2l1^+^ cells constitute only a small fraction of that population, responses to strong acid and water likely depend on NE cells outside the Pkd2l1^+^ subset. Responses to high NaCl were likewise unaffected, consistent with our previous observation that Ascl1⁺ cells are dispensable for this stimulus^12^ (Fig. 2H, I). The persistence of these responses also argues against a general loss of laryngeal afferent function following depletion of labeled sensory neurons.

Finally, despite the sensitivity of both Pkd2l1^+^ taste cells and a subset of solitary Pkd2l1^+^ NE cells to chloride depletion, swallowing responses to this stimulus did not differ significantly between ablated animals and littermate controls (Fig. 2I). This indicates that, although chloride depletion activates cells within this population, their loss alone does not abolish the resulting swallowing reflex (Fig. 2I). Together, our findings show that cells labeled by Pkd2l1-Cre are necessary for swallow responses to mild acidity, but not to strong acid, water, high salt, or chloride depletion.

### Chloride depletion does not drive pan-epithelial calcium influx

Most sensory stimuli are detected by a dedicated receptor expressed in a specialized cell type. However, unlike most ligands, depletion of extracellular chloride could affect any cell with a chloride conductance. Given that chloride channels are expressed throughout the airway epithelium^38^, chloride depletion could activate the epithelium broadly rather than selectively activating a discrete sensory cell population. To test this possibility, we imaged calcium responses in tracheal explants from mice expressing a calcium sensor broadly throughout the airway epithelium (*Nkx2.1-Cre; Rosa26^LSL-tdTomato,GCaMP6f^*).

Mechanical stimulation with a blunt probe evoked a large calcium wave across the tissue, demonstrating that epithelial cells are capable of dynamic changes in intracellular calcium (Fig. 3A). Despite this capacity, removal of extracellular chloride did not evoke broad responses in 6 of 7 preparations, nor did high extracellular potassium in any of the 7 preparations. The lack of high-potassium responses is consistent with voltage-gated calcium channels being restricted to a small subset of airway epithelial cells, including NE cells^12^. Importantly, the absence of widespread responses to these stimuli was not attributable to functional deterioration of the preparation, as a second mechanical stimulation evoked a calcium response comparable to the first (Fig. 3A). Together, these data show that the airway epithelium is broadly mechanosensitive but not broadly responsive to chloride depletion.

**Figure 3.**
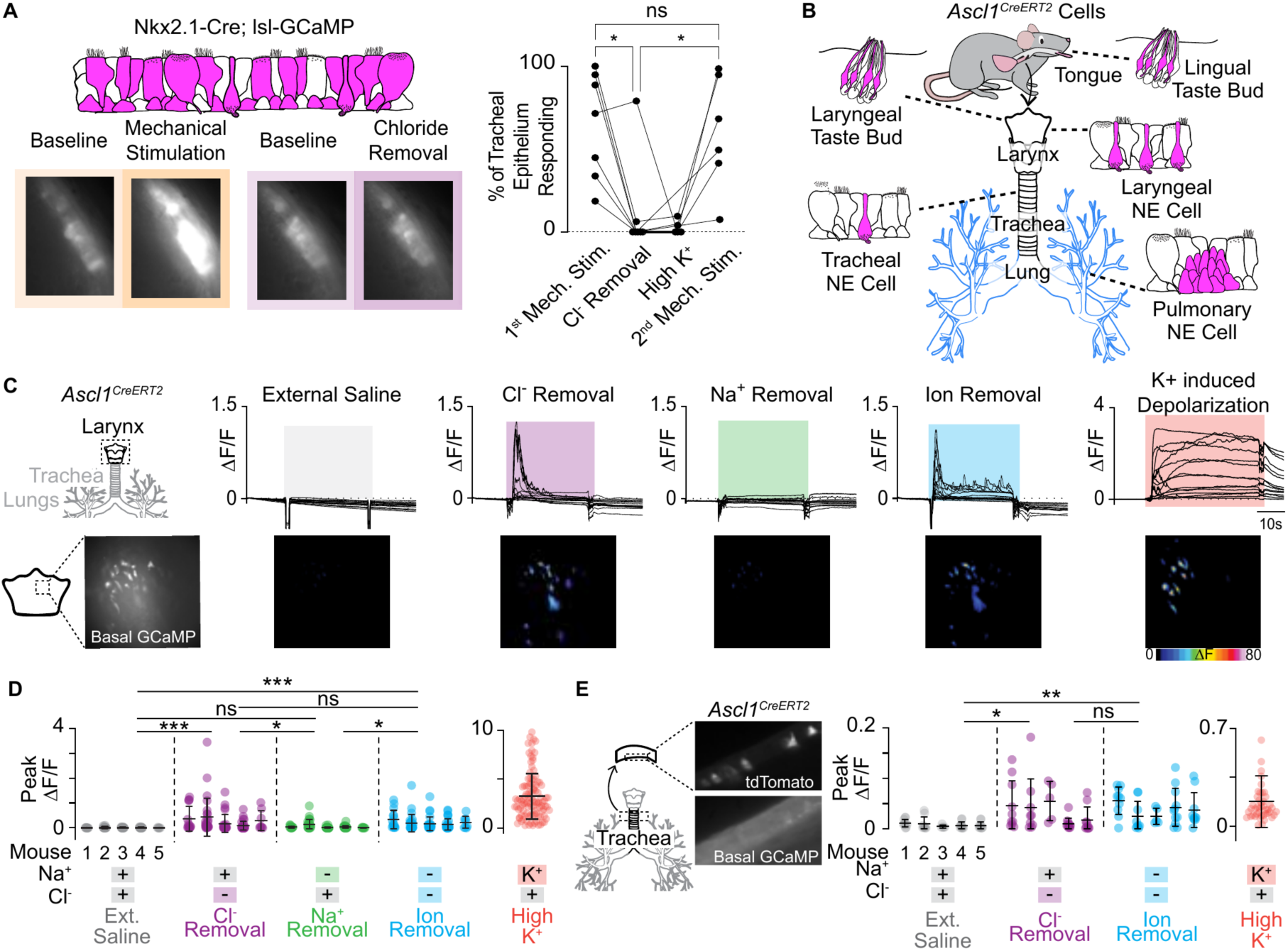
Chloride depletion activates laryngeal and tracheal NE cells but does not broadly activate the airway epithelium. (A) Calcium responses of the tracheal epithelium in *Nkx2.1-Cre; R26 ^LSL-tdTomato-GCaMP6f^* mice, in which GCaMP is expressed in all airway epithelial cells (schematic, magenta). Representative images at baseline and during mechanical stimulation (left) and at baseline and during chloride removal (right). Percentage of the imaged field of tracheal epithelium showing a calcium response to a first mechanical stimulation, chloride removal, high K^+^, and a second mechanical stimulation; lines connect measurements from the same preparation. Mixed-effects analysis with Šídák’s multiple comparisons test, n = 7 preparations from 4 mice. (B) Schematic of the populations labeled by *Ascl1^CreERT2^*. (C-E) Calcium responses of laryngeal (C, D) and tracheal (E) NE cells in *Ascl1^CreERT2^; R26 ^LSL-tdTomato-GCaMP6f^* mice. (C) Basal GCaMP fluorescence (left), with ΔF/F traces (top) and pseudocolored ΔF images (bottom) during perfusion of external saline, ion removal, Na^+^ removal, Cl^-^ removal and high K^+^. (D, E) Peak ΔF/F of laryngeal (D) and tracheal (E) NE cells during each perfusion, with cells grouped by mouse (1-5). Note the different y-axis scales in (D) and (E); response amplitudes are not comparable between the two preparations because there was higher background signal in tracheal preparations. High K^+^ is plotted on a separate axis. TdTomato and basal GCaMP fluorescence in the trachea are shown in (E). Ionic composition of each solution is indicated below; all solutions were 290 mOsm. Nested one-way ANOVA with Tukey’s multiple comparisons test, with cells nested within mouse. n = 106 cells (8-28 cells per mouse, D) and 45 cells (5-10 per mouse, E) from 5 mice. * P < 0.05, ** P < 0.01, *** P < 0.001 and **** P < 0.0001. Color indicates solution identity, as labeled in each panel.

### Neuroendocrine cells sense chloride depletion

The absence of widespread epithelial calcium responses to chloride depletion suggested that sensitivity to this stimulus may indeed be restricted to specialized cell populations within the airway epithelium. Although Pkd2l1^+^ cells responded to this stimulus, they were not necessary for chloride-evoked aspiration reflexes. We previously found that tracheal and laryngeal NE cells respond broadly to water^12^; however, we did not test whether removal of extracellular ions could be sensed by these cells. We therefore asked whether NE cells are sensitive to ion depletion independently from changes in osmolarity. To test this, we performed calcium imaging in tracheal and laryngeal explants (*Ascl1^CreERT2^; Rosa26^LSL-tdTomato,GCaMP6f^*). *Ascl1^CreERT2^* labels all airway NE cells, as well as type III taste cells of the tongue and arytenoid folds (Fig. 3B)^12^. These type III taste cells are also co-labeled by *Pkd2l1-Cre*^12^. Given our earlier characterization of Pkd2l1^+^ cells, we therefore restricted our analysis to solitary NE cells residing outside taste buds and the region enriched in solitary Pkd2l1^+^ NE cells.

In laryngeal NE cells, removal of extracellular chloride or all major extracellular ions evoked robust calcium responses that were significantly larger than those elicited by external saline or removal of sodium ions (Fig. 3C, D). Although these responses were reproducible across preparations (5 mice, 8-28 cells per preparation), within each preparation only a subset of the NE cells responded to chloride removal (46, 53, 22, 21 and 37% for mice 1-5, respectively) or ion removal (60, 46, 37, 28 and 50% for mice 1-5, respectively). The modest increase in the number of cells sensitive to ion removal (280 mM sorbitol) compared to chloride removal may reflect chelation of luminal calcium by gluconate^39^, the impermeant anion we substituted for chloride. Responses to chloride removal nonetheless persisted in explants, presumably because basolateral calcium remained available. Importantly, heterogeneity in ion sensitivity was not attributable to a loss of cellular excitability as NE cells broadly responded to depolarization by high potassium (Fig. 3C). Moreover, sensitivity to chloride and ion depletion was not restricted to laryngeal NE cells, as tracheal NE cells showed the same response pattern (Fig. 3E). Together, our findings identify a subset of NE cells across the airway whose ionic selectivity closely matches that of chloride-evoked swallowing (Fig. 1C, D), suggesting that these cells may mediate airway protective reflexes.

### Airway neuroendocrine cells are intrinsically sensitive to chloride depletion and necessary for chloride-evoked swallowing

Although our explant imaging identified a subset of NE cells that are sensitive to chloride depletion, it remained unclear whether this sensitivity was cell-intrinsic or whether these cells were activated indirectly by signals released from neighboring epithelial cells. To distinguish between these possibilities, we examined calcium responses in dissociated NE cells from *Ascl1^CreERT2^; Rosa26^LSL-tdTomato,GCaMP6f^* mice. For these experiments, we used the ion depletion solution because gluconate rapidly chelates free extracellular calcium when the solution is applied to dissociated cells. Thus, we compared the responses of dissociated NE cells to ion removal and water.

While water robustly activated a large subset of NE cells (13 of 17 cells), responses to ion removal were smaller and less frequent (7 of 17 cells) (Fig. 4A). Most cells that were responsive to ion removal also responded to water (6 of 7 cells), whereas a subset of water-responsive cells was insensitive to ion removal (7 of 13 cells, Fig. 4A). The fraction of cells responsive to ion removal was consistent across preparations from different mice (n = 5 mice, Fig. 4B), and responses were reproducible across repeated applications of the ion-removal solution (n = 8 cells, Fig. 4B). Heterogeneity in ion sensitivity is consistent with our explant imaging, in which only approximately half of the NE cells responded to ion depletion (Fig. 3C). Importantly, only water caused cells to swell (Fig. 4C), indicating that ion removal can activate NE cells independently of hypo-osmotic swelling.

**Figure 4.**
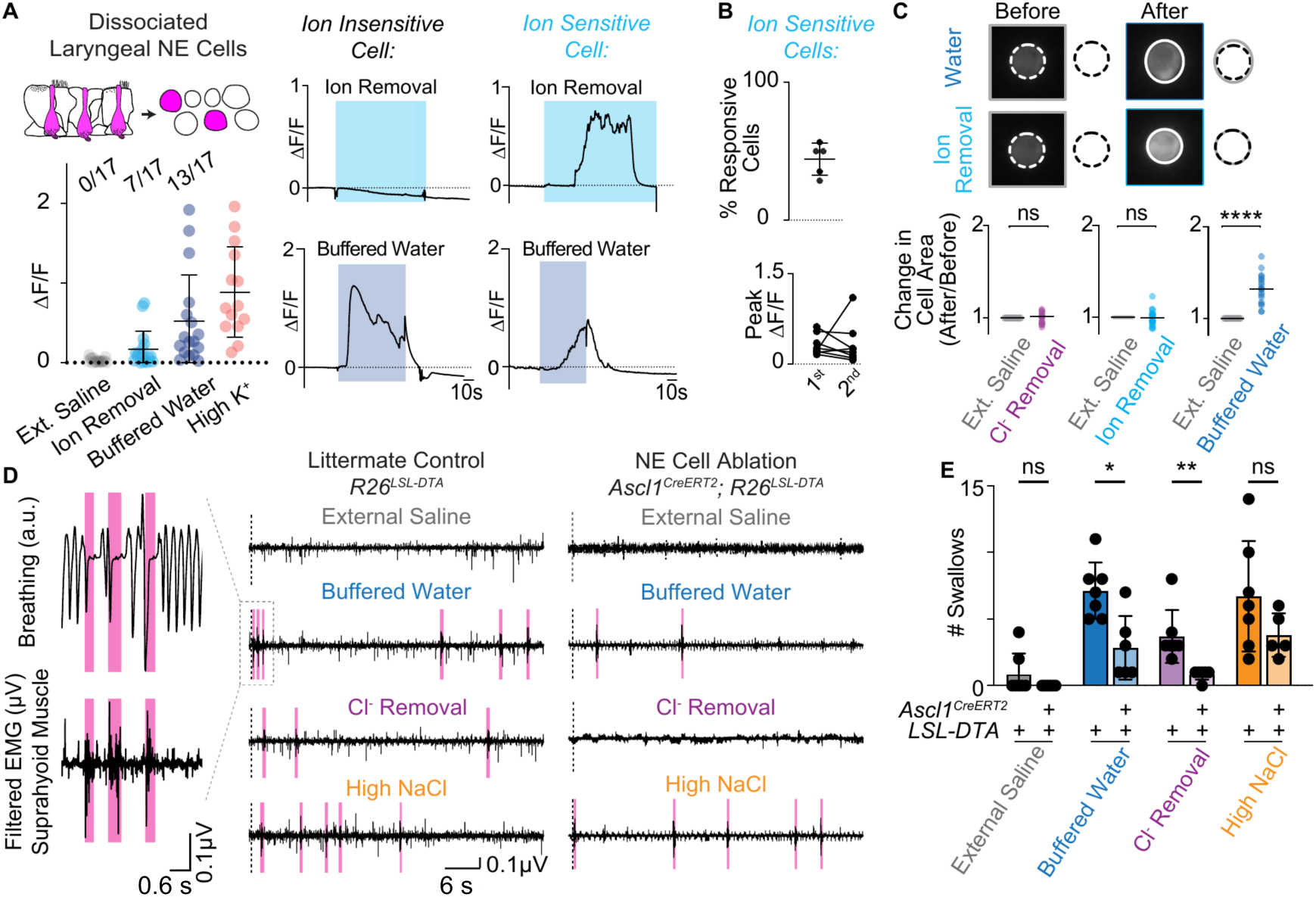
NE cells are intrinsically sensitive to ion depletion and are necessary for chloride-evoked swallowing. (A) Calcium responses of dissociated laryngeal NE cells (schematic, magenta, *Ascl1^CreERT2^; R26 ^LSL-tdTomato-GCaMP6f^*). Peak ΔF/F during perfusion of external saline, ion removal, buffered water and high K^+^ (left); numbers above each condition give the cells responding out of 17, and gray shading indicates the response threshold. Representative traces from an ion-insensitive cell (middle) and an ion-sensitive cell (right) during ion removal (top) and water (bottom); note the different y-axis scales. n = 17 cells, one cell per coverslip, from 4 mice. (B) Responses of ion-sensitive cells. Percentage of cells responding to ion removal in each dissociation (top); each point is a separate dissociation from a separate mouse, n = 5 mice. Peak ΔF/F of individual cells during a first and second application of the ion-removal solution, separated by 10 min (bottom); lines connect the same cell, n = 8 cells. Cells were dissociated from *Ascl1^CreERT2^; Ai14* mice and loaded with Fura-2-AM, and ΔF/F is the change in the 340/380 ratio. Paired t-test, P = 0.94. (C) Change in cell area during Cl^-^ removal, ion removal and water. Representative images of single cells before and after perfusion of water (top) and ion removal (bottom); dashed outlines mark the cell before perfusion and solid outlines after, with each outline reproduced at right for comparison. Cell area after perfusion was normalized to the same cell’s area before perfusion and compared between external saline and each test solution (bottom), n = 20 cells. Wilcoxon matched-pairs test comparing change in normalized area after external saline or test solution. (D) Swallowing in mice with NE cells ablated (*Ascl1^CreERT2^; R26^LSL-DTA^*) and in littermate controls (*R26^LSL-DTA^*), all treated with tamoxifen. Representative filtered EMG traces during perfusion of external saline, buffered water, Cl^-^ removal and high NaCl; swallows are marked in magenta. Inset (left) shows breathing and filtered EMG for the boxed swallows at 10× expanded timescale. (E) Number of swallows evoked by each solution, n = 5–6 mice. Mann-Whitney test comparing responses in ablated and control mice for a given solution. * P < 0.05, ** P < 0.01, *** P < 0.001 and **** P < 0.0001. Color indicates solution identity, as labeled in each panel.

Having established that a subset of NE cells is intrinsically sensitive to ion depletion, we next asked whether the broader NE population marked by *Ascl1^CreERT2^*, which includes the *Pkd2l1-Cre*-labeled cells, is necessary for swallowing evoked by chloride depletion. To test this, we depleted NE cells (*Ascl1^CreERT2^; Rosa26^LSL-DTA^*), as previously described^12^, and measured stimulus-evoked swallowing alongside Cre-negative littermate controls (*Rosa26^LSL-DTA^*). Both groups were treated with tamoxifen. Control animals swallowed robustly in response to buffered water and chloride removal (Fig. 4D, E). In contrast, depletion of Ascl1^+^ cells significantly diminished responses to water, as previously observed^12^, and nearly abolished responses to chloride removal (Fig. 4D, E). This reduction was stimulus-specific, as responses to high NaCl remained unaffected, consistent with our previous finding that NE cells are dispensable for swallowing evoked by this stimulus^12^. Together, these findings show that the Ascl1^+^ cells of the larynx and trachea, including NE and taste cells, are required for swallowing evoked by extracellular chloride depletion.

## DISCUSSION

The larynx guards the entrance to the airway and is exquisitely sensitive to anything that is not air^6^. Water is among the most potent laryngeal stimuli, evoking swallowing, apnea and cough across mammalian species^23–25,29^. Unlike chemical ligands with a dedicated receptor, water is detected indirectly, through dilution of the fluid already present within a tissue^16–20^. We now show that a fall in luminal chloride is sufficient to evoke protective swallowing. Inhaled aerosols lacking a permeant anion also evoke airway protective reflexes in humans^40^. Given that chloride channels are expressed throughout the airway epithelium, chloride depletion could be detected broadly. Instead, we observed calcium responses in two specialized sensory epithelial cell types: type III taste cells of the larynx and solitary NE cells of the larynx and trachea. Moreover, these cells were necessary for the reflexive response to chloride depletion.

Chloride efflux is a well-established excitatory mechanism. Immature neurons, olfactory sensory neurons and the terminals of primary sensory afferents all maintain elevated intracellular chloride levels, so that opening of chloride channels leads to chloride efflux and membrane depolarization^41–45^. We propose that depleting extracellular chloride reverses the electrochemical gradient of chloride in Ascl1^+^ cells, leading to membrane depolarization. In airway NE cells, and likely laryngeal type III taste cells, such depolarization could activate T-type voltage-gated calcium channels (CaV)^12^. Because these channels open at a relatively negative membrane potential^46^, even modest depolarization could evoke calcium influx. However, whether chloride removal generates sufficient depolarization to reach this activation threshold depends on two properties of the cell^47,48^. The first is the intracellular chloride concentration, which sets the chloride equilibrium potential and thus influences the resting membrane potential. The second is the fraction of membrane conductance carried by chloride, which determines how far the membrane potential shifts when extracellular chloride is removed.

Variations in these electrophysiological properties may also explain why only a subset of NE cells responded to chloride depletion in both explants and dissociated cells. Because NE cells responded broadly to high potassium, cells insensitive to chloride depletion were nevertheless capable of reaching the threshold for CaV channel activation and generating calcium responses when depolarized directly. This heterogeneity in ion sensitivity is therefore unlikely to arise downstream of depolarization. It may instead reflect variation in either of the two cellular properties described above: in the transporters that establish intracellular chloride concentrations or in the chloride channels that determine the fraction of resting membrane conductance carried by chloride. Similarly, variation in potassium conductance could also influence chloride sensitivity by altering the resting membrane potential. Together, variation in these electrophysiological properties could give rise to a continuum of chloride sensitivity across the NE cell population. Alternatively, the observed heterogeneity may reflect the presence of a molecularly distinct subtype of chloride-sensitive NE cells.

Although chloride sensitivity in NE cells provides a mechanism through which the airway can detect water, our ablation experiments suggest that this mechanism alone cannot account for water-evoked swallowing. Indeed, ablation of NE cells nearly abolished swallowing evoked by chloride removal but only partially reduced behavioral responses to water. The persistence of water-evoked swallowing suggests that water may also be detected by an additional sensory population, potentially through sensitivity to hypo-osmolarity. This possibility, together with our findings on mild acidity, suggests that the larynx relies on several sensory populations, each tuned to a different property of aspirated material, with mild acidity reported by taste cells (Pkd2l1^+^ cells), chloride depletion by NE cells, and hypo-osmolarity potentially by an unidentified population. The potency of water as a laryngeal stimulus may therefore arise from its ability to simultaneously alter several properties of the airway surface liquid (ASL), thereby engaging multiple sensory populations that together provide layers of protection for the lung.

Although water represents an extreme deviation from the ASL composition, the sensory mechanisms that detect these changes may also enable the airway to detect other aspirated substances. In particular, cells sensitive to extracellular chloride depletion could respond to any aspirated fluid whose chloride concentration is sufficiently lower than that of the ASL. Indeed, ingested liquids vary widely in osmolarity and ionic composition relative to the ASL. For example, saliva is higher in potassium and lower in chloride, while milk is rich in calcium and potassium but low in sodium and chloride^49,50^. Fruit juices, in contrast, are acidic and derive most of their osmolarity from sugars rather than salts^51^. Even solid foods reach the larynx as saliva-containing material, whose composition is determined by both the food and the saliva carrying it^52^. Consequently, swallowing routinely exposes the entrance of the airway to fluids whose ionic composition differs from that of the ASL. Because any of these fluids may be aspirated, the sensory mechanisms underlying water detection may serve more broadly to detect changes in the luminal environment caused by other aspirated substances.

Changes in the ASL composition, however, may also arise independently of aspiration. For example, the epithelial ion transport processes that maintain the ASL composition are altered in asthma, in chronic obstructive pulmonary disease and following respiratory viral infection^53–57^. Whether these alterations reduce luminal chloride sufficiently to activate NE cells remains unknown. Nevertheless, this raises the possibility that the same sensory mechanism that detects aspirated material could also be recruited in disease. More broadly, NE cells may report not only acute aspiration events but also the ongoing state of the airway surface.

## MATERIALS AND METHODS

### Animals

Mouse breeding, housing and use was approved by the Stanford Animal Care and Use Committee (Protocol #34954) and UCSF Animal Care and Use Committee. All animals were adult aged >8 weeks for behavior experiments and >6 weeks for imaging experiments, mixed sex, housed in groups and on a C57BL/6 background. Mice were maintained in 12hr light/dark cycle with food and water provided *ad libitum*.

The following mice have been previously described and are publicly available from The Jackson Laboratory: *Ascl1^CreERT2^* (#012882)^1^, *tg(Pkd2l1-IRES-Cre)*^2^, Ai14 (*Rosa26^LSL-tdTomato^*, #007914), *Nkx2.1-Cre* (#008661), ROSA-DTA (*Rosa26^LSL-DTA^* #009669)^3^, and iDTR (*Rosa26^iDTR^*, #007900)^4^. For ex vivo and dissociated calcium imaging experiments, we used Salsa6f (*Rosa26^LSL-tdTomato,GCaMP6f^*, #031968) because we could not easily identify NE cells with only GCaMP expression, as they are rare cells with low basal fluorescence of GCaMP. Genotyping was performed on lysed ear punches with standard protocols available from The Jackson Laboratory. Cre-negative littermates were used as controls for ablation experiments.

#### Tamoxifen induction of CreERT2 recombination

Tamoxifen (Sigma-Aldrich #T5648) was batch prepared by diluting 20 mg/mL in corn oil (Sigma #C8267) in sterile conditions. Tamoxifen was rotated at 37 °C overnight in the dark before being aliquoted and stored at –20 °C. Intraperitoneal (i.p.) injections of 100 mg/kg were used. Unless otherwise stated, mice were used within one week after tamoxifen injection.

#### Diphtheria toxin ablation of cells expressing the diphtheria toxin receptor

Diphtheria toxin (List Labs, catalog #150) was batch prepared by diluting 1 mg/mL in saline (Sigma #C8267) to a final concentration of 5 µg/mL in sterile conditions. Diphtheria toxin was then aliquoted and stored at –20°C. Intraperitoneal (i.p.) injections of 50 µg/kg diphtheria were used. Unless otherwise stated, mice were used within one week after diphtheria injection.

#### Tissue dissection, fixation and immunohistochemistry staining

All tissue was harvested as described above. For preparing cryosectioned slices, tissues were cryopreserved in 30% sucrose at 4 °C for one day. Tissues were blotted on a kimwipe and embedded in Tissue-Tek® O.C.T. (Sakura, #4583) in a cryomold (Electron Microscopy Sciences, #62534-10) and frozen on dry ice. Blocks were stored at -80 °C until cryosectioning. Coronal sections of the larynx/trachea were cryosectioned at -20 °C using a Leica CM 30503 cryosectioner to cut 40 μm slices onto superfrost plus microscope slides (Fisher #12-550-15) with 6-8 sections per slide. Henceforth, slides were protected from light. Slides were dried at room temperature for 2 hrs before being stored for up to 3 months at -20 °C. Slides at RT were washed 2x PBS for 5 min, permeabilized with 0.2% Triton-X in PBS for 20 min, blocked with 5% normal goat serum/0.3% Triton-X in PBS (blocking buffer) for 1-2 hr. Slides were incubated with primary antibody in diluted blocking buffer (1:1 blocking buffer:PBS) overnight at 4oC. The next day they were washed 3x with 0.2% Triton-X in PBS for 10 min at RT, incubated with secondary antibody (1:500) and DAPI (1:1000) in diluted blocking buffer for 1-2 hrs at RT, washed in 0.2% triton-X in PBS for 10 min and washed 2x in PBS for 5 min. PBS was removed and prolong gold antifade (Thermo Fisher #P36931) was added with a coverslip (Fisher #12-548-5M). Primary antibodies used were anti-5HT (Rabbit, ImmunoStar #20080, 1:500), anti-PGP9.5 (Rabbit, Abcam #ab10404, 1:500), and anti-PGP9.5 (Guinea pig, Abcam #ab10410, 1:500). Secondary antibodies were a combination of anti-Goat, anti-Rabbit, anti-Guinea pig IgG H&L Alexa Fluor in 488, 568 and 647 channels (Sigma,1:500).

#### Microscopy and imaging

Confocal imaging was performed in the UCSF Nikon Imaging Core. All cryosectioned samples were imaged using a Nikon Ti inverted microscope with Andor Borealis CSU-W1 Spinning Disk and Andor Zyla 4.2 cMOS camera. Cryosections were imaged using 40x (Nikon, air, NA = 0.95) objective. Images shown in figures are FIJI maximum z projections. Quantification of histological overlap of antibodies was done in FIJI by analyzing single image planes.

#### Dissociated NE cell preparations

All cells used for imaging were from *Ascl1^CreERT2^; Salsa6f* animals. Mice were treated with tamoxifen and then NE cells were dissociated between 3-7 days later. For all dissections we asphyxiated animals with CO2 and perfused the right cardiac ventricle with PBS. We removed the thymus and heart before dissecting the airway by cutting the bottom of the esophagus with the airway attached and pulling to the top of the larynx. The airway with lungs still attached was dissected right above the larynx by placing dissection scissors flush to the base of the skull.

The airway explant was placed in a Sylgard dish (Dow Corning #4019862) filled with external saline (in mM): 140 NaCl, 3 KCl, 1.8 CaCl2, 1 MgCl2, 10 HEPES, 5 Glucose with a pH of 7.4 and 290 mOsm. Then we carefully removed all lung tissue, external cartilage, muscles, and bones. The larynx was defined as the region inferior to the pharynx and superior to the trachea. Before dissociation, the trachea and larynx were separated and carefully cut into smaller pieces before being placed in an Eppendorf tube filled with chilled external saline. For dissociation, tissue was incubated in 700 µL of filtered papain solution for 15 min rotating at 37°C, then 700 µL of filtered collagenase/dispase solution for 20 min rotating at 37 °C. Papain solution was 3% papain suspension (Worthington #LS003126), 0.2% saturated sodium bicarbonate (Sigma-Aldrich #S5761) and 0.667 mg/mL L-cysteine (Sigma #C7352) in phenol red-free HBSS (Sigma-Aldrich H6648). Collagenase/dispase solution was 4 mg/mL collagenase Type 2 (Worthington #LS004176) and 4.7 mg/mL dispase II (Sigma-Aldrich #D4693) in phenol red-free HBSS. After dissociation, we added 150 µL of FBS and then centrifuged the samples at 200 g for 2 min at 4°C, removed supernatant and then added 700 µL of quench solution: 10% FBS (R&D systems S11650H), 2mM EDTA and 625 µg/mL DNAse (Sigma, #DN25). We triturated the quench solution with a 200 µL pipette. We centrifuged the samples at 200 g for 2 min at 4°C, removed the supernatant, and resuspended with 1 mL of pre-warmed advanced DMEM/F12 containing 10% FBS, 1% penicillin/streptomycin and 1x GlutaMAX. Then the cells were spun down (200 g), supernatant was removed and the cells were again re-suspended with 80 µL of DMEM per coverslip. 80 µL of cell suspension was plated on 12 mm round coverslips (Bellco Glass #194310012A) that were coated in laminin (Gibco #3278316). For laminin coating, ethanol sterilized coverslips were dried in a petri dish and then 100 µL of 10 µg/mL laminin diluted in 0.5% poly-D lysine was added and incubated at 37o C, 5% CO2 for 2 hrs. Coverslips were washed 3x with sterile water and 3x with DMEM. Cells were plated with pre-warmed advanced DMEM/F12 containing 10% FBS, 1% penicillin/streptomycin and 1x GlutaMAX. Cells were left overnight in 37°C, 5% CO2 incubator then imaged the next day.

#### Ex vivo airway cellular calcium imaging with GCaMP

For mice that were *Ascl1^CreERT2^; Salsa6f*, they were treated with tamoxifen and then airway tissue explants were dissociated between 3-7 days later. For mice that had Pkd2l1^+^ expression in the larynx we used *Pkd2l1-Cre; Salsa6f* animals. Dissection of airway was as described in dissociation section. For Ascl1^+^ explant imaging, tracheal rings were oriented in the transverse plane with the epithelial layer flush against the bottom of the coverslip in an imaging chamber and then adhered using small amounts of super glue applied to the outside cartilaginous part of the airway. We then imaged GCaMP responses using an Olympus 1X71 inverted microscope. Imaging cells close to the coverslip with an inverted microscope maximized stability of the cell in the focal plane when solutions were applied. For the mechanical stimulation of the *Nkx2.1-Cre* tracheal explants, we used a blunted borosilicate glass pipette (Sutter Instrument #207552) controlled by a micro-manipulator. Each explant was stimulated enough to cause physical shift of the trachea explant in frame but not enough to cause visible damage to the epithelium. For both Ascl1^+^ and Pkd2l1^+^ imaging of solitary laryngeal NE and Pkd2l1^+^ tastebud recordings, the larynx was isolated and cut open between the arytenoid folds to expose the intact epiglottis on the other side. The tissue was oriented so that all epithelial cells were facing up and then pinned with stainless steel minutien pins (0.1 mm diameter; Fine Science Tools #26002-10) to Sylgard in a dish for top-down imaging. We then imaged GCaMP responses using an upright microscope (BOB, Sutter Instrument) with a 40X water-immersion objective (LUMPLFLN40XW, NA 0.8, Olympus). Images were collected at a frame rate of ∼4 Hz.

Since repetitive application of solutions had the potential of desensitizing cellular responses, we cut the larynx down the middle to provide at least two tissue sections for two imaging opportunities for each mouse. Therefore, each set of imaging videos is the tissues’ first time being exposed to all solutions. Each video of explant calcium responses was separated by solution, but the ROI never changed between videos, and we adjusted focus to keep the same cell in focus before the start of each video. Focus was never altered during video acquisition. All solutions had pH of 7.4 and 290 mOSM. The first application was external saline, the second was Chloride Removal Solution which consisted of (in mM): 140 Na-Gluconate, 3 K-Gluconate, 1.8 CaCl2, 1 Mg-Gluconate, 10 HEPES, and 5 Glucose. Third was Ion Removal Solution which consisted of (in mM): 280 Sorbitol, 1.8 CaCl2, 1 MgCl2, 10 HEPES, 5 Glucose. Fourth (if applied) was Sodium Removal which consisted of (in mM): 140 NMDG(Cl), 3 KCl, 1.8 CaCl2, 1 MgCl2, 10 HEPES, and 5 Glucose. The final solution applied was always High Potassium Solution which consisted of (in mM): 3 NaCl, 140 KCl, 1.8 CaCl2, 1 MgCl2, 10 HEPES, and 5 Glucose. Stimuli were applied using a transfer pipet.

Imaging acquisition was 600 frames long. Each test solution was applied around frame 100 and was exchanged back to external saline around frame 400. Each cell that was responsive to High Potassium solution in the last acquisition was analyzed by drawing an ROI around the cell in ImageJ and mean fluorescence for every cell in every frame across all videos was extracted using Multi Measure. ΔF/F was calculated as (F − F₀)/F₀, where F₀ was the cell’s mean fluorescence over baseline frames ∼1-30. Peak ΔF/F was defined as the largest local maximum in the ΔF/F trace (a frame greater than both neighboring frames) across the recording. A cell was called responsive to a solution if its peak ΔF/F was strictly greater than the highest peak ΔF/F recorded in external saline. The external saline values were pooled across all mice for each preparation. In the trachea ex vivo preparations, the traces experienced a downward drift caused by photobleaching that artificially lowered the peak ΔF/F values. To correct for this, a moving baseline B(t) was computed as the median of a 31-frame window (approximately 3 s) centered on each frame. Collective dips across all traces in a prep were bridged over so they did not pull B(t) down. During a detected event, B(t) was held at the level just before the event and then ramped to the level after it, so the running median could not absorb the response. The corrected trace was (F − B(t))/B(t). The local baseline was the median up to 100 frames before the event began. For the mechanical stimulus protocol using *Nkx2-Cre*, the epithelium was sampled without bias using a grid instead of segmenting individual cells due to the broad labeling of the line. A freehand outline of the epithelium was drawn on a projection of the stack and saved. An ImageJ macro then divided the outline’s bounding box into a 36 x 30 grid of equal rectangular ROIs (1,080 tiles). Mean fluorescence for every tile in every frame was extracted with Multi Measure. In Python, a tile was kept for analysis only if its center fell inside the freehand outline. Tiles affected by tissue shift were excluded by hand. Each tile’s responsiveness was scored as a z-score: the mean ΔF/F in the response window (identified by hand) minus the baseline mean ΔF/F, divided by the baseline SD. A tile was called responsive if z ≥ 2 and |ΔF/F| ≥ 0.02. Percent responsive was calculated per slice.

#### Dissociated NE Cell Calcium imaging with GCaMP

We dissociated tissues from *Ascl1^CreERT2^; Salsa6f* mice as described above and performed experiments on an Olympus 1X71 inverted microscope. We took each round coverslip that had cells attached and imaged it as it sat in an imaging chamber. We perfused external saline, followed by Ion Removal Solution, followed by HEPES Water which consisted of (in mM): 10 HEPES, 1.8 CaCl2, and 1 MgCl2, and finally followed by High Potassium Solution. Since Water and High Potassium Solution both had the potential to desensitize cellular responses during repetitive application, each set of imaging videos showed cell(s) that were being exposed to these solutions for the first time. In rare cases where cells of interest were washed away over the course of imaging, the coverslip was doubly exposed to Chloride Removal and Ion Removal solutions in the second round of acquisition videos focused on a new cell, but once Water or High Potassium Solution touched the coverslip it was always considered the last acquisition for the sample. All solutions were applied using a transfer pipet. Cells were analyzed as previously described in the ex vivo airway cellular calcium imaging with GCaMP section and designated responsive under previously mentioned criteria.

For the analysis of responsiveness to ion removal solution after 10 min in Figure 4B, cells dissociated from the larynx of *Ascl1^CreERT2^; Ai14* mice were loaded with 10 μM Fura-2-AM (Invitrogen) and 0.01% Pluronic F-127 for 1 hr in HBSS. Experiments were conducted on the Olympus 1X71 inverted microscope and 340 nm and 380 nm images were captured sequentially at a rate of ∼10 Hz. Fura experiments had videos 350fr long with Baseline being 0-50fr, external saline being added at 50fr and aspirated at 100fr, Ion Removal Solution was added at 150fr and aspirated and replaced with external saline at 275fr. The imaging chamber with the cells then sat at RT for 10 min in external saline before the same order of stimuli was presented again on the same cell. Using FIJI, the cell’s fluorescence was background corrected and then the ratio of 340 nm to 380nm was calculated: ((340Cell – 340Background)/(380Cell – 380Background)). We calculated the change in Fura Ratio at these different sections of the video compared to baseline to get the Peak ΔF/F values in response to Ion Removal before and after 10 minutes of recovery.

### Protective swallow assay

#### Experimental animals and genetic ablation strategies

Swallowing assays were performed in wild-type (WT) mice and mice subjected to genetic ablation of distinct populations of laryngeal chemosensory cells. To investigate the contributions of airway neuroendocrine (NE) cells and laryngeal type III taste cells to stimulus-evoked swallowing reflexes, we employed two diphtheria toxin-based genetic ablation strategies: tamoxifen-inducible, Cre-dependent expression of diphtheria toxin fragment A (*Ascl1^CreER^; Rosa26^LSL-DTA^*) and Cre-dependent expression of the diphtheria toxin receptor (*Pkd2l1-Cre; Rosa26^LSL-DTR^*). The *Ascl1^CreER^* line was used to target the broader population of airway NE cells as well as laryngeal type III taste cells, whereas the *Pkd2l1-Cre* line was used to target laryngeal type III taste cells and a subset of solitary serotonergic NE cells. For DTA-mediated ablation experiments, all mice were treated with tamoxifen for three consecutive days and tested one week following the final administration, with the experimenter blinded to genotype. For DTR-mediated ablation experiments, experimental mice and Cre-negative littermate controls were treated in parallel with diphtheria toxin (DTX; 50 ng per body weight, 50 µg/kg) for three consecutive days and tested one week following the final administration, with the experimenter blinded to genotype.

#### Anesthesia and animal preparation

For the laryngeal perfusion assay, mice were anesthetized with urethane (approximately 1–1.20 g/kg body weight). Urethane was dissolved in saline at a concentration of approximately 66.7 mg/mL and allowed to dissolve completely before administration (approximately 30 min). The injection volume was calculated according to the body weight of each animal, typically using 18 µL/g body weight. In some experiments, the injection volume was reduced to 16–17 µL/g body weight to account for variability in anesthetic responsiveness. Anesthetic depth was assessed by monitoring responsiveness to the toe-pinch reflex. Mice typically lost responsiveness within 5–6 min following urethane administration. Surgical preparation commenced only after the absence of a toe-pinch response was confirmed.

#### Surgical preparation for laryngeal perfusion

Anesthetized mice were positioned supine on a metal plate, with their paws secured using adhesive tape. The airway was surgically exposed, and the surrounding tissue was retracted using suture thread. A breathing cannula (Jelco IV Catheter, 20G) was inserted into the trachea immediately above the sternum to maintain respiration independently of laryngeal perfusion. An inflow cannula (Radiopaque Catheter, 18G) was advanced through the mouth towards the larynx until a mechanically evoked swallow was observed. The cannula was then retracted slightly and secured in position by sealing the mouth and nose with a silicone sealant (World Precision Instruments, Kwik-Cast). An outflow cannula (Radiopaque Catheter, 18G) was inserted into the trachea three tracheal rings rostral to the breathing cannula. The outflow cannula was stabilized externally using a clay mold rather than being directly secured to the trachea. A four-channel peristaltic pump (Gilson MINIPULS 3) was used to deliver and withdraw solutions through the inflow and outflow cannulas, respectively. This configuration enabled controlled perfusion of stimuli across the laryngeal and tracheal mucosa while maintaining spontaneous respiration through the separate breathing cannula.

#### Solutions

Mildly acidic solutions were based on external saline in which HEPES was replaced with 10 mM MES, giving (in mM): 140 NaCl, 5 KCl, 1.8 CaCl₂, 1 MgCl₂, 10 MES and 5 glucose, titrated to pH 6.5 or pH 5.5 with HCl^5^. The strongly acidic solution contained (in mM): 140 NaCl, 5 KCl, 25 citric acid, 1.8 CaCl₂ and 1 MgCl₂, with divalent cations added after the citric acid; this solution was not titrated and had a pH of approximately 2. Unless otherwise stated, solutions used for stimulus-evoked swallowing were identical to those described above for calcium imaging. Osmolality of each solution is given in the stimulus paradigms below.

#### Stimulus delivery and perfusion protocol

All liquid stimuli were perfused at a constant flow rate of approximately 0.55 mL/min (9.09 µL/s). Within each experimental paradigm, stimuli were presented in a fixed order across animals. Prior to stimulus presentation, the airway was perfused with external saline for 50 s to remove residual secretions, debris, and other material that could potentially influence stimulus-evoked swallowing responses. This initial wash was followed by 30 s of air perfusion. Each stimulus was subsequently presented three times, with each application lasting 10 s and successive applications separated by 10 s of air perfusion. Following the third stimulus application, air was perfused for an additional 30 s. To minimize carryover between experimental conditions, the airway was subsequently perfused with external saline for 60 s, followed by 40 s of air perfusion before presentation of the next stimulus. This sequence was repeated for each stimulus within the experimental paradigm. External saline was presented as the initial negative control, and a hyperosmotic stimulus, high NaCl, was included as a positive control for the responsiveness of the preparation. At the conclusion of each experimental series, mechanical stimulation was applied by advancing the outflow cannula towards the larynx to evoke swallowing. This served as an additional functional control to confirm that the mouse retained the capacity to initiate swallowing reflexes.

#### Monitoring of swallowing responses

Swallowing responses were monitored by recording respiratory activity and electromyographic (EMG) activity from the suprahyoid muscles. A swallowing event was defined as a transient interruption of respiration (apnea) coinciding with a burst of suprahyoid EMG activity. Respiratory and EMG signals were temporally synchronized. Custom MATLAB scripts were used to visualize the raw and integrated EMG signals and the corresponding respiratory activity. The number of swallows evoked during each stimulus condition was quantified.

#### Experimental quality control and exclusion criteria

Adequate perfusion and respiratory function were monitored throughout the experiment. Experiments were terminated if continuous and consistent movement of air or liquid through the perfusion system could not be maintained because of cannula obstruction, leakage, or inappropriate cannula placement, as these issues prevented reliable control of stimulus delivery. When animals exhibited progressive respiratory depression or increasing difficulty breathing during the assay, the experiment was immediately terminated, the animal was euthanized by cervical dislocation and they were excluded from analysis.

The responsiveness of the preparation was assessed throughout the experiment and at its conclusion. In some animals, robust swallowing responses were observed during the initial stimulus presentations but progressively diminished over the course of the assay, coinciding with a reduction in respiratory rate. These observations were considered indicative of deterioration of the preparation, potentially associated with excessive anesthetic depth. Animals exhibiting such progressive respiratory depression accompanied by a markedly attenuated response to the positive-control stimulus were excluded from analysis. Additionally, animals that failed to exhibit a swallowing response to mechanical stimulation at the conclusion of the assay were also excluded, as the functional integrity of the swallowing reflex could no longer be confirmed.

### Experimental stimulus paradigms

**1) Identification of ionic determinants of water-evoked swallowing** To investigate the properties of water responsible for eliciting swallowing, WT mice were exposed to a series of solutions in which pH, osmolality, and ionic composition were manipulated. Stimuli were presented in the following order: external saline (negative control), unbuffered drinking water, HEPES-buffered water, ion removal, Na^+^ removal, K^+^ removal, Cl^-^ removal, and high NaCl (positive control).
**2) Contribution of Ascl1-expressing cells to stimulus-evoked swallowing** *Ascl1^CreER^; Rosa26^LSL-DTA^* mice and corresponding control animals were subjected to the following stimulus series following tamoxifen treatment: external saline (295 mmol/kg), HEPES-buffered water, Cl- removal, and high NaCl (1,395 mmol/kg).
**3) Contribution of Pkd2l1-expressing cells to acid-evoked swallowing.** *Pkd2l1-Cre; Rosa26^LSL-DTR^* mice and Cre-negative littermate controls were subjected to the following stimulus series following diphtheria toxin treatment: external saline, pH 6.5, pH 5.5, pH 2, and high NaCl.
**4) Contribution of Pkd2l1-expressing cells to stimulus-evoked swallowing** *Pkd2l1-Cre; Rosa26^LSL-DTR^* mice and Cre-negative littermate controls were subjected to the following stimulus series following diphtheria toxin treatment: external saline (295 mmol/kg), HEPES-buffered water, Cl- removal, mildly acidic solution (pH 5.5), and high NaCl (1,395 mmol/kg).

#### Exclusion criteria, blinding, randomization and replication

Histology: within a slide, no cells were excluded. Dissociation: we generally only dissociated one tissue per day, so we were not blinded to source of NE cells. Calcium imaging: cells whose calcium signals did not return to baseline after applying stimuli or were not responsive to a final application of High K^+^ solution were excluded. Stimulus-evoked swallowing assay: For DTR- or DTA-mediated ablation swallow assays, the experimenter was blinded to genotype. External saline was the initial negative control, and a hyperosmotic stimulus, high NaCl, was included as a positive control for the responsiveness of the preparation. At the conclusion of each experimental series, mechanical stimulation was also applied as an additional functional control to confirm responsiveness. Animals exhibiting progressive respiratory depression accompanied by a markedly attenuated response to high NaCl were excluded from analysis. Additionally, animals that failed to exhibit a swallowing response to mechanical stimulation at the conclusion of the assay were also excluded. For all experiments, mice were randomly allocated from different cages of male and female mice for analyses. Exclusion criteria were preestablished and used with no reduction of data during analysis.

#### Statistics

Statistical analyses were performed in GraphPad Prism. Before analysis, we used the Shapiro–Wilk normality test. When data were normally distributed without large differences in variance, we used parametric tests. Otherwise, we used the comparable non-parametric test. We adjusted the P values accordingly when multiple tests were conducted.

Solutions delivered to the same animals or the same cells were compared with a Friedman test followed by Dunn’s multiple comparisons test, comparing each solution to external saline (Figs. 1E, 2C and 2G). Because not every animal received every solution in the full stimulus series, swallowing responses in Figure 1C and 1D were compared with a Kruskal–Wallis test followed by Dunn’s multiple comparisons test against external saline. Swallowing in ablated animals and littermate controls was compared with a Mann–Whitney test for each solution (Figs. 2H, 2I and 4E). Peak ΔF/F of laryngeal and tracheal NE cells was compared with a nested one-way ANOVA followed by Tukey’s multiple comparisons test, with cells nested within mouse (Fig. 3D, E). The proportion of tracheal epithelium responding to each stimulus was compared with a mixed-effects analysis followed by Šídák’s multiple comparisons test (Fig. 3A). Repeated applications of the ion-removal solution to the same cell were compared with a paired t-test (Fig. 4B), and changes in cell area were compared with a Wilcoxon matched-pairs signed rank test (Fig. 4C).

The unit of analysis is given in each figure legend. For stimulus-evoked swallowing, each point is one animal. For calcium imaging, each point is one cell, except in Figure 2C, where each point is one taste bud cluster, and in Figure 3D and 3E, where cells are nested within mouse. Respiratory traces and EMG burst amplitudes in Figure 1F and 1G are shown descriptively.

Data are represented as mean ± SD unless otherwise stated. In figures, * P < 0.05, ** P < 0.01, *** P < 0.001 and **** P < 0.0001.

## ACKNOWLEDGEMENTS

We thank D. Julius for his mentorship, advice and support, and for his generosity in allowing this project to begin in his laboratory and continue in ours. We thank members of the Julius laboratory, T. Clandinin and M. Maduke, and E. Figueroa for helpful discussions. We thank C. Ballard (Sutter Instrument) for technical assistance, the UCSF Nikon Imaging Center for microscopy support, and the animal care staff at Stanford University and UCSF. We also thank Buddy Li for the unwavering support he gives.

## AUTHOR CONTRIBUTIONS

Conceptualization: L.F.S. Methodology and investigation: E.H., S.S.L., P.C., K.C., S.N., and L.F.S. Formal analysis: E.H., S.S.L., P.C., and L.F.S. Visualization: L.F.S. Funding acquisition: L.F.S. and S.S.L. Supervision: L.F.S. Writing: E.H., S.S.L. and L.F.S. with comments from all authors.

## DATA AND CODE AVAILABILITY

All data supporting the findings of this study are available from the corresponding author upon reasonable request.

